# Predictive modeling of starter unit incorporation in bacterial nonribosomal peptides based on condensation starter domains

**DOI:** 10.64898/2026.12.13.773687

**Authors:** Kyle Axt, David Meijer, Jaclyn B. Vu, Molly Megraw, Marnix H. Medema, Justin J. J. van der Hooft, Barbara Terlouw, Benjamin Philmus

## Abstract

Starter-acylated nonribosomal peptides (SANs) are an important class of natural products and their lipid portion can impact observed bioactivity. These lipid units can be introduced through various biosynthetic mechanisms, with condensation starter (C_start_) domains in nonribosomal peptide (NRP) synthetases (NRPSs) being the most prevalent. To date, no cheminformatics survey of NRP starter units incorporated by C_start_ domains has been conducted, and there are no predictive algorithms to characterize the incorporated precursor, hampering structural prediction during genome mining. Here, we analyzed SANs and their associated biosynthetic gene clusters (BGCs). We surveyed the chemical diversity of NRPS condensation starter domain substrates and identified patterns in acyl chain backbone properties such as chain length, functional groups, and saturation. We present three machine learning classifiers to predict three substrate properties: aromaticity, starter size and β-hydroxylation. The best-performing models achieved internal held-out accuracies of 95.1%, 74.1%, and 80.0% for aromaticity, starter size and β-hydroxylation, respectively. From the trained models, we inferred feature importances and mapped them onto a C_start_ domain crystal structure for visualization. This work will enable better predictions of BGC products from genomic data and support further research into C_start_ domain specificity.

---

Nonribosomal peptides (NRPs) comprise a structurally diverse set of biomolecules, with various ecological roles and applications, including roles as diverse as antibiotics, anticancer agents, and agrochemicals^1,2^. Their production is encoded by biosynthetic gene clusters (BGCs): groups of genes that are typically co-localized on the genome^1,3^. Although NRPs consist largely of proteinogenic and nonproteinogenic amino acid building blocks, and malonyl units in the case of NRP-polyketide (PK) hybrid structures, they can contain an *N*-terminal acyl group. These acyl groups vary in their properties: they can be aromatic or aliphatic, and have varying chain lengths, unsaturation patterns, and hydroxylation patterns. Because the diversity in acyl starters extends beyond just fatty acyl chains, the term lipopeptide would be too narrow to describe this class of compounds. We will refer to NRPs with an *N*-terminal acyl starter as starter-acylated NRPs (SANs) to differentiate them from other lipopeptides biosynthesized by other mechanisms such as lipidation of ribosomally and post-translationally modified peptides^4^. This group includes clinically approved antibiotics (e.g., daptomycin) and surfactants (e.g., surfactin) as well as aromatic acylated compounds such as the iron-chelating compound enterobactin.

The potential of NRPs as antibiotic agents is well recognized due to their structural diversity, which makes it difficult for microbes to evolve a single molecular mechanism to evade them, as with β-lactam antibiotics^5^. Therefore, NRPs, particularly SANs, are a critical tool in combating bacterial resistance to conventional antibiotics^6^. For example, the decanoic acid-containing NRP daptomycin has proven to be an effective antibiotic capable of combating the resilient methicillin-resistant *Staphylococcus aureus*^3,7^. The SAN structure of daptomycin is directly responsible for its mechanism of action. Ca^2+^ binding to the cyclic peptide core masks its anionic charge and makes the molecule amphiphilic, allowing the decanoyl acyl tail to insert into the bacterial membrane, while the peptide core specifically recognizes lipid II in the presence of phosphatidylglycerol. Together these interactions form a tripartite complex between daptomycin, phosphatidylglycerol, and lipid II at the division septum, thereby disrupting the peptidoglycan biosynthesis machinery and triggering cell death prior to daptomycin’s distribution throughout the cell membrane^8^. For daptomycin, optimal antibiotic potency requires a specific acyl tail length. Deviating from the naturally occurring C_10_ chain reduces antibiotic activity for shorter tails (C_6_ to C_9_), while a longer acyl chain correlates with increased antibacterial potency. However, longer acyl chains (C_11_ to C_14_) resulted in increased *in vivo* toxicity in animal models^9,10^, highlighting the fine tuning of biological activity with varying acyl chain lengths

The peptide scaffold of a SAN is assembled by one or more nonribosomal peptide synthetases (NRPSs), which are encoded as part of a BGC^3^. NRPSs are multi-modular enzymes that assemble peptides through a *thio-*template mechanism. They typically contain several elongation modules. Each module typically contains the necessary domains to activate, incorporate, tether, and modify one amino acid at a time and, canonically, consists of a condensation domain, an adenylation domain, and a peptidyl carrier protein domain^11^. In the case of SANs formed by NRPS systems, the biosynthesis is initiated by the incorporation of an acyl unit, which can be derived from a variety of sources, in a process known as acyl initiation. While there has been significant research into the formation of peptide natural products, including how amino acid monomers are selected by adenylation domains^12–14^, bioinformatic analysis of the acyl tail structure remains limited. There is currently no published method for the prediction of acyl tails in NRPS BGCs.

Several types of acyl initiation have been discovered and described in the biosynthesis of various SAN structures. For example, mycosubtilin acyl initiation involves the activation of palmitic acid from the primary metabolism by the acyl ligase domain of the PKS-NRPS BGC (Figure 1a.i). Palmitic acid is activated by a fatty acyl-AMP ligase (FAAL) domain as acyl-adenosine monophosphate mixed anhydride, which is subsequently tethered to the 4’-phosphopantheinyl (4’-PP) arm of the acyl carrier protein as a thioester^15,16^. The palmitoyl thioester is subsequently elongated by a malonyl-CoA unit to generate a 3-oxo-octodecanoic acyl unit by a polyketide synthase module, which is converted to the 3-amino-octodecanoic acyl unit that is incorporated into mycosubtilin. In contrast, the daptomycin BGC contains a stand-alone fatty acid ligase (Figure 1a.ii) that selects fatty acids for acyl initiation^17,18^. The surfactin BGC does not contain an acyl ligase or FAAL for selecting fatty acids (Figure 1a.iii). Instead, these BGCs use Coenzyme A-bound 3-hydroxy fatty acids (3-OH-acyl-CoA) that are most frequently synthesized by activation of the free carboxylate by LcfA or YhfL, followed by coupling to Coenzyme A. The 3-OH-acyl group is then coupled to a thiolation domain-tethered glutamate by the condensation domain of the large surfactin synthetase subunit 1 (SrfAA)^11^. Selection for the acyl tails of the calcium-dependent antibiotics (CDA) is specifically coordinated (Figure 1a.iv) through the BGC’s *fab* operon (fatty acid biosynthesis). This operon includes two FAD-dependent oxidases that produce the epoxidized tail^19^.

Tailoring of the resulting fatty acid tail and the peptide can occur during assembly or after^20^. Factors that may affect the final tail structure include ligases and oxidases in the BGC. Three common types of acyl tail tailoring include desaturation (e.g., friulimicin), Cβ-modification including hydroxylation and amination (e.g., mycosubtilin and surfactin), and epoxidation (e.g., CDAs)^15^. SANs which incorporate an aliphatic starter often exist as mixtures of SANs with differing acyl tail chain lengths and structures, implying relaxed substrate specificity^21^. This is supported by precursor-directed biosynthesis, where diverse fatty acids can be incorporated into a SAN and alter compound titers^10^. However, the size and structure of the acyl tail incorporated into a natural product are likely also driven by evolutionary pressure to produce a bioactive metabolite.

Several mechanisms have been shown to influence the pool of available starter structures. Literature suggests at least four determining factors governing the selectivity of lipids for inclusion as the acyl tail as the starter unit of a SAN: (1) acyl ligase presence in BGC and/or genome (activation), (2) Condensation starter (C_start_) domain selectivity of the BGC (recruitment), (3) general lipid metabolism (availability), and (4) tailoring enzyme presence in the BGC (tailoring).^20,22^ Some in vitro studies have been conducted to modulate substrate specificity by substituting residues within the protein’s acyl tail-binding region. Key residues for specificity were identified, and by modifying the C_start_ domain, larger acyl chains could be incorporated, increasing chain length from C_2_ to C_16_.^23^

Here, we survey the starter units incorporated into SANs through the action of C_start_ domains. Currently, there is no commonly used method to predict the substrates of C_start_ domains. Phylogenetic similarity has been used in the past with tools such as the Natural Product Domain Seeker (NaPDoS)^24,25^ to distinguish between different types of condensation domains, but it is not currently used to determine substrate specificity. Here, we developed a machine learning approach for bacterial C_start_ domain sequences to predict starter acyl type (aromatic or aliphatic), aliphatic starter size (SCFA, ≤6 carbons; MCFA, 7-9 carbons; LCFA ≥10 carbons), and β-hydroxylation for aliphatic starters, and compared the model’s predicted output to a phylogenetic approach. Because size categories and β-hydroxylation labels were defined for aliphatic starters, these two properties were modelled only within the aliphatic subset. These predictive approaches will aid in predicting SAN molecular structures from their coding BGCs and contribute to effective screening of bacteria of interest for cultivation or engineering.

**Figure 1.**
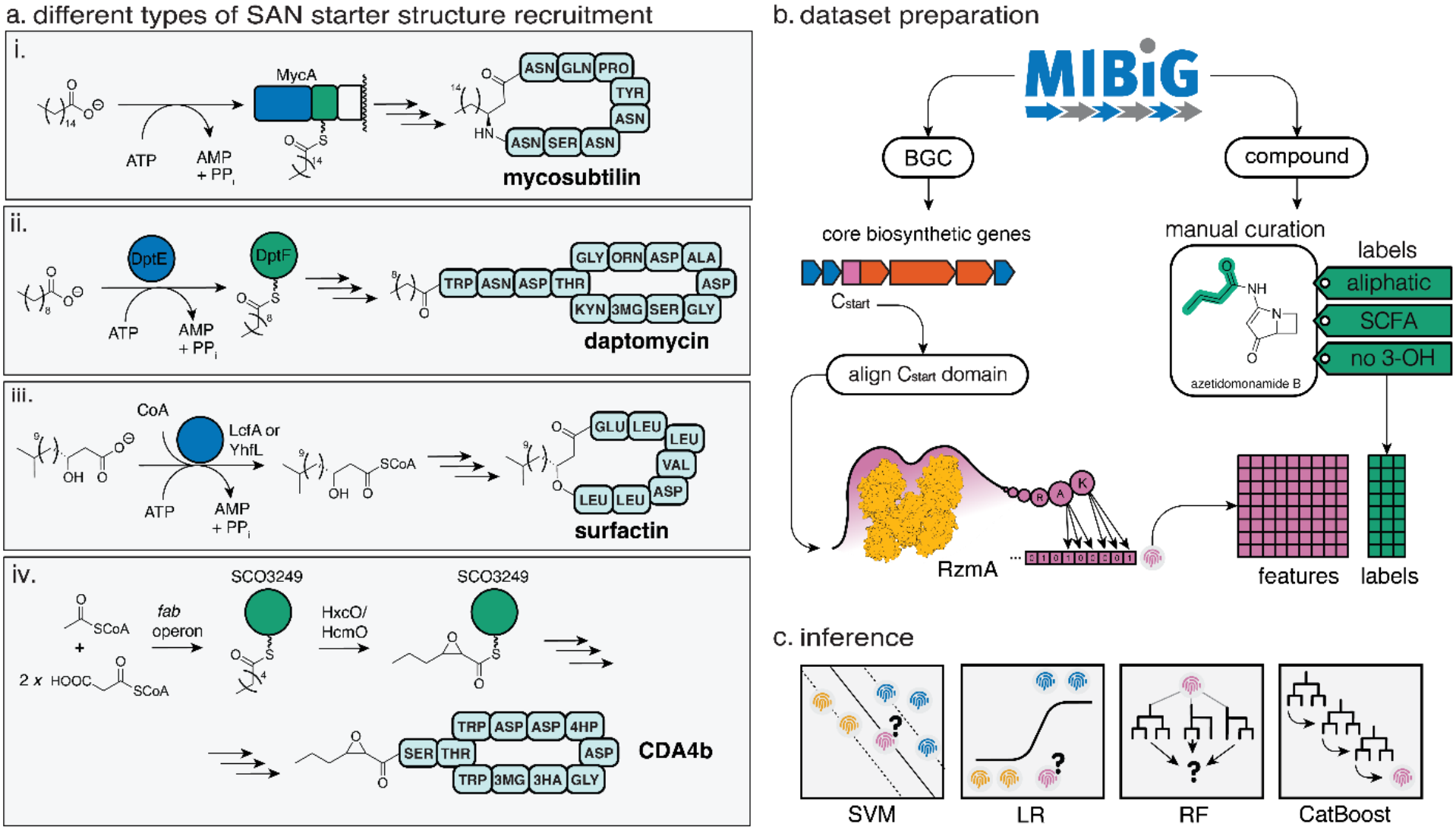
Predicting C_start_ domain substrate specificity. **a**) Examples of different acyl initiation mechanisms. i. Joint fatty acyl-AMP ligase (FAAL) and carrier in the biosynthesis of mycosubtilin, ii. Standalone acyl-AMP ligase and carrier in the biosynthesis of daptomycin, iii. CoA ligase in the biosynthesis of surfactin, iv. ACP-tethered hexanoyl precursor produced by the CDA fatty acid biosynthetic machinery in the biosynthesis of CDA4b. Non-proteinogenic amino acid abbreviations: ORN=ornithine; KYN=kynurenine; 3MG=3-methylglutamic acid, 4HP=4-hydroxyphenylglycine; 3HA=3-hydroxyasparagine. **b**) BGCs and their associated compounds are retrieved from MIBiG version 4^26^ C_start_ domains are characterized as feature vectors, and starter units are parsed from the associated compounds to generate class labels. **c**) The featurized data are used to train support vector machine (SVM), logistic regression (LR), random forest (RF), and CatBoost models with five-fold cross-validation. Well-performing models can be interpreted to infer C_start_ substrate property prediction.

## Results & Discussion

### Structural diversity of fatty acid tails reflects metabolic pathways and functional constraints

To catalogue the NRP starter units incorporated by C_start_ domains, we extracted 196 bacterial BGCs from MiBIG version 4 that contained at least one C_start_ domain, an eligible SAN SMILES (i.e., parseable by RDKit and has a carboxylic acid functional group), a manual aromatic or acyl classification, and species annotation. Of these 196 BGCs, 195 were present in bacterial genomes, while the remaining BGC (BGC0000350) was identified from a marine tunicate microbiome sample. Nevertheless, 16S rRNA sequencing suggests it is derived from a known bacterial symbiont, *E. frumentensis*. The two largest genera in the dataset were *Streptomyces* and *Pseudomonas*, accounting for 53 and 32 BGCs (34 C_start_ domains from 32 BGCs), respectively (Figure S1A). As a result, both are more heavily represented than the other taxa.

The curated dataset comprises 382 compound-associated records from 196 BGCs. Defined starter structures were available for 376 records representing 192 BGCs, and their structural variation is summarized in Figure 2. Aliphatic starter structures are overwhelmingly saturated (Figure 2a), with 198 of 254 entries (78%) containing no carbon-carbon double bonds. When double bonds are present, they are located near the β-carbon of the acyl chain. The degree of backbone saturation of the fatty acid tail is important, as saturation modulates the flexibility of the acyl tail.

The most common starter size of aliphatic starter units in our dataset was ten carbons, followed by fourteen, eight, twelve, and six carbons (Figure 2b). This is unsurprising since lipid polyhydroxyalkanoate (PHA) is generally between six and fourteen carbon atoms long. PHA is a widely used storage polymer subunit in bacteria, derived from fatty acids^27,28^. The observation of peaks at even starter sizes results from lipid fatty acid metabolism, where two carbon atoms are incorporated sequentially during chain elongation^29^. However, the distribution of starter units incorporated by C_start_ domains was not uniform across the included bacterial taxa (Figure S1B). For example, C_start_ domains in this dataset from *Pseudomonas* were overwhelmingly involved in the biosynthesis of long-chain fatty acid (≥10 carbons) containing SANs, while aromatic starters were the most common class in *Streptomyces* (24 of 53 domains). The C_start_ domains found in *Bacilli* predominantly incorporated medium-chain fatty acids (7-9 carbons) and long-chain fatty acids, while those in *Betaproteobacteria* were involved in the formation of both of short chain (≤6 carbons) and long-chain fatty acid (≥10 carbons) containing SANs.

Every analyzed aliphatic starter was represented in its carboxylic acid form (Figure 2c). Additionally, the β-carbon of aliphatic starters is by far the most frequently substituted backbone position for all three classes: SCFA, MCFA, or LCFA. It also showed the highest diversity of the functional groups assessed, although this diversity was shared with other positions in SCFA and MCFA. Substitutions at the β-carbon positions consisted primarily of hydroxylations: 42.8% of aliphatic starters with a C3 position carried a hydroxyl moiety there, accounting for 80.8% of all detected non-carboxylic hydroxyl groups on aliphatic SANs. The presence of hydroxyl groups at the β-carbon position is a common modification, as β-hydroxylated fatty acids are commonly formed during bacterial fatty acid metabolism^29^. Additionally, the presence of a β-hydroxy group can facilitate head-to-tail macrocyclization in SANs, through ester-bond formation with the peptide C-terminus.

Interestingly, β-carbon hydroxylation seems most prevalent in LCFA starter units, while methyl groups near the carboxy group appear most commonplace in MCFA starter units (Figure 2c). Epoxidation at the β-carbon is only found in SCFA starter units from CDA SANs. LCFA starter units also display methyl groups near the end of the aliphatic chain. The prevalence of methyl groups likely results from lipogenesis^30,31^. Odd-chain-length and methylated fatty acid tails can all be produced by bacterial primary metabolism through α-keto acids derived from valine, leucine, and isoleucine, where the branched methyl groups in the amino acids are retained at the ω-terminus of fatty acids derived from these amino acids.

A PCA of the chemical fingerprints of aromatic and aliphatic starter units (Figure 2d) shows that aromatic and aliphatic starter units are unsurprisingly less similar than the different aliphatic starter unit size classes. 2,3-dihydroxybenzoic acid is the most prevalent aromatic starter unit. Aliphatic classes are much less distinct from one another, indicating high structural similarity. Because we used a radius of two bonds for Morgan fingerprinting, acyl chains that differed only in length clustered together. For example, all saturated β-hydroxylated starters from the various classes can be found clustered together in the bottom left of the PCA.

Figure 2b shows the total carbon count of each starter structure. Figures 2c and 2d use the curated size labels in the dataset. For eight of the 254 aliphatic records, the stored label corresponds to a larger congener produced by the same domain. This observation agrees with the fact that C_start_ domains are somewhat promiscuous, but do generally tend to have an upper size limit for their substrates.

Overall, the structural analysis of fatty acid tails shows that structural diversity among SAN fatty acid tails is limited and appears to be largely governed by general lipid metabolism, as these fatty acids are commonly recruited from the pool of available fatty-acids within the cell. Most BGCs do not include additional mechanisms to generate acyl subunits and are therefore reliant on fatty acid precursors present in the cellular pool, which are synthesized by primary metabolism. The three major groups of tailored moieties that differentiate the tails are β-hydroxylation, methylation, and saturation, all of which mainly occur on or near the β-carbon atom.

**Figure 2:**
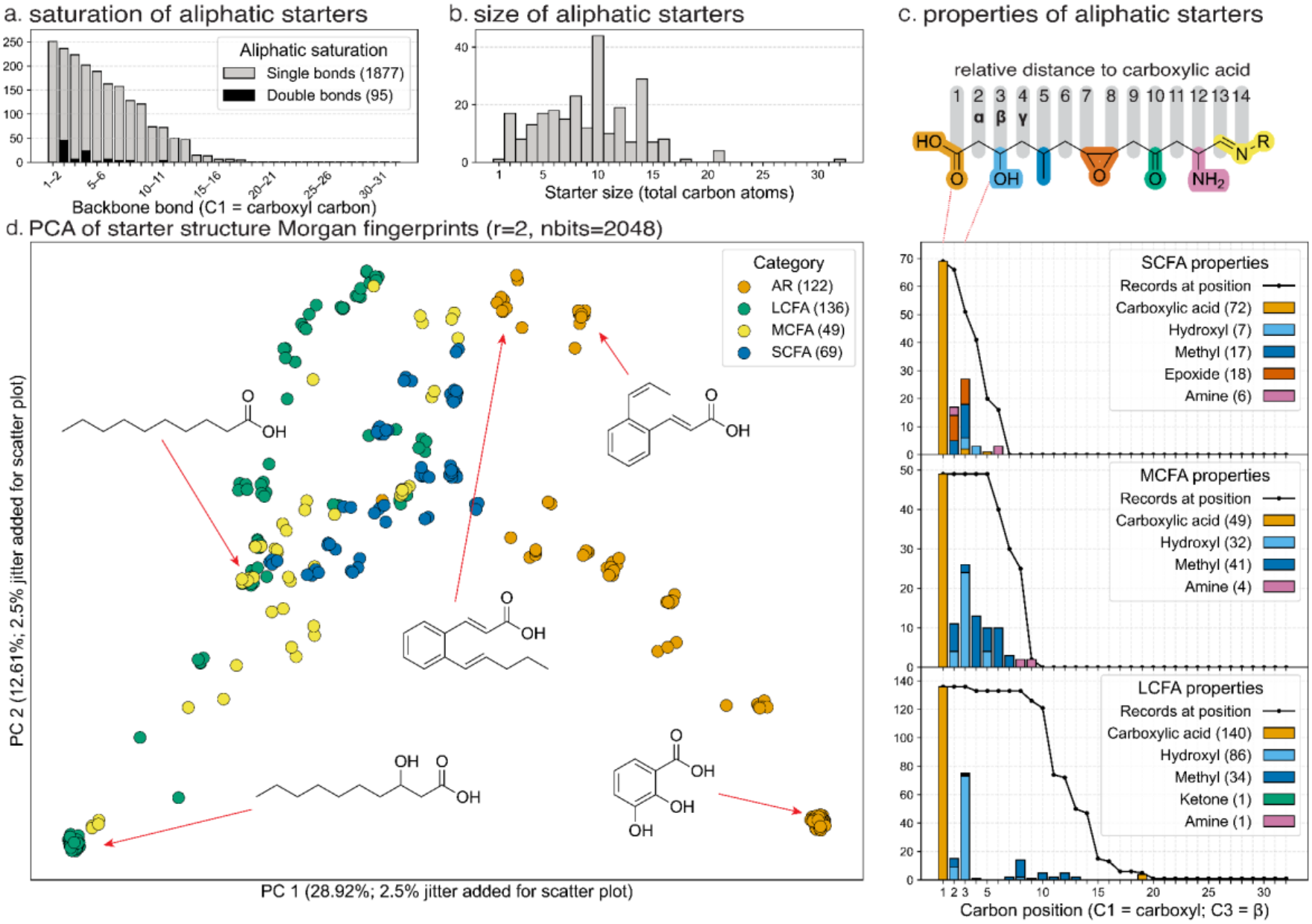
Structural overview of aromatic and aliphatic starter groups. **a)** Bond saturation per backbone position in aliphatic starter structures. **b)** Size of aliphatic starter structures. **c)** Structural summaries of the three aliphatic starter structure categories per backbone position, relative to their carboxylic acid group. **d)** The Morgan fingerprints (radius 2, number of bits 2048) of all extracted aromatic and aliphatic starter group structures are visualized in a dimensionality-reduced space (PCA) along principal components 1 and 2. A small amount of jitter was applied to the scatterplot. Aromatic (AR) SANs are those which have any aromatic moiety.

### Substrate specificity prediction of C_start_ domains

Next, we trained various machine learning models to determine if characteristics of the incorporated NRP starter can be predicted from the sequence of the C_start_ domain. To evaluate predictive performance, approximately 20% of the dataset was set aside as an held-out test set that was not used in any way during model training. The best results were seen for aromaticity prediction. CatBoost correctly classified 39 of 41 entries (95.1%; balanced accuracy: 96.7%; macro-F1: 0.941; Figure 3a.i). RF and SVM each achieved 90.2% accuracy, while LR achieved 85.4%. Across 100 repetitions of five-fold cross-validation on the full aromaticity dataset, CatBoost achieved a mean accuracy of 93.2%, with a standard deviation of 1.2 %.

To identify predictive residues, we extracted feature importances from the CatBoost model trained on the entire dataset. Residue indexes were mapped onto a reference crystal structure of the C_start_ domain from RzmA (rcsb:7C1S^23^) (Figure 3b.i). The most informative residues were 96, 98, 924, and 936 (in the aligned sequences), which all have close proximity to the acyl tail of the substrate, suggesting that these residues may contribute to substrate recognition. We also created a sequence logo plot to observe the residue frequency differences between the aromatic and non aromatic labeled C_start_ domains (Figure S3a & b). The sequence logo plots showed clear differences in the residue distribution at the positions. We observed changes in the frequency of residues at different positions. The most significant shifts from non-aromatic to aromatic in the logo plots were at position 98 (G/A/S → E/H/Q), where the most common residues switched from small and non-polar to large and polar, and 936 (N/S → A/G), where the most common residues switched from medium sized and polar to small and non-polar. We also noticed a decrease in amino acid diversity at all of the positions going from the non-aromatic position plots to the aromatic position plots, but this could be due to lower substrate diversity. The most common aromatic substrate, 2,3-dihydroxybenzoic acid, comprises 51.6% (63 of 122) of the aromatic compound-associated records.

We benchmarked our machine learning method against phylogenetic placement, currently the only way to predict the substrate and activity of a condensation domain. For example, this method is used to categorize types of condensation domains such as in NaPDOS^32^, but is not currently used to determine substrate specificity. We also compared two different methods for creating the phylogenetic tree in order to determine if tree quality significantly impacted performance. FastTree, the model used in NaPDOS, was much faster (<15 seconds), while iqtree2 took much longer to build the tree (several hours), but is presumably of a higher quality. The CatBoost model (95.1%) performed roughly on par with phylogenetic tree placement (test accuracy: iqtree2 92.1%, FastTree 92.6%).

Classifying acyl chain size was more challenging: the CatBoost model was the best performing ML model (test acc.: 74.1%; c.v. acc.: 67.9%, s.d.: 2.37%; Figure 3a.ii). The model achieved the highest accuracy for LCFA starters, likely because they were overrepresented in the dataset. On the test set, other models did not perform as well in terms of accuracy, and the CatBoost model also had a higher balanced accuracy and F1 score (bal. acc.: 69.9%, macro F1: 0.712, Table S8). Phylogenetic placement for acyl chain size prediction achieved an accuracy of 70.9% with iqtree2 and 72.4% with FastTree, which were both lower than the CatBoost test set evaluation accuracy (74.1%) but higher than the full dataset cross validation accuracy (69.9%). The acyl chain size was a much more complex problem in comparison to the other two binary classifications. It is possible that acyl chain size is determined by many residues, each with a minimal effect on substrate specificity. Phylogenetic placement, which takes into account all of the residues in the alignment, considers these small variations across the whole proteins which have a small effect on substrate binding. With the ML methods, we iteratively removed the least important residues, which may have removed minimally important residues but also decreased the probability of overfitting. A practical consideration is that constructing a new phylogenetic tree takes much longer than evaluation with a trained ML model for the classification of a new C_start_ domain. Although FastTree is still rapid, evaluating hundreds or thousands of C_start_ domains or a C_start_ domain from a distantly related bacterial genus using ML classification would produce significant time savings.

Finally, we built a classifier to predict β-hydroxylation of aliphatic starter units. LR and SVM tied for the highest held-out accuracy at 80.0% (20/25). LR was selected because it had a higher balanced accuracy (79.8% versus 79.2%) and macro-F1 (0.799 versus 0.788) among the tied models (Figure 3a.iii). LR identified 9 of 12 hydroxylated starters (sensitivity 0.750), compared with 7 of 12 for SVM (sensitivity 0.583; Table S9). Repeated full-data cross-validation favored SVM (mean accuracy 80.66%, SD 1.68%) over LR (77.54%, SD 2.20%) and CatBoost (77.47%, SD 2.59%). The accuracy of β-hydroxylation prediction using phylogenetic placement was lower than the two best-performing ML methods, LR and SVM (75.4% for FastTree and 73.8% for iqtree2). The eight most predictive residues were mapped to the condensation starter domain of RzmA (rcsb:7C1S^23^), showing that these residues appeared to be positioned where they can interact directly with the β-carbon hydroxyl moiety of the lipid (Figure 3b.ii). The most important residues were 98, 818, and 936 (alignment positions). Notably, positions 818 and 936 are in the correct position to interact with the substrate as the side chains of these amino acids are in proximity to the β-carbon atom is located. We also generated sequence logo plots for the important positions for β-hydroxylation prediction (Figure S3C & D). The most notable difference was at 818, where the most prevalent residue went from methionine for the non β-hydroxylated C_start_ domains to glutamate for the β-hydroxylated domains. As this position would directly interact with the β-substitution on the acyl chain, it’s possible that the shift to glutamate could facilitate hydrogen bonding with the hydroxyl on the substrate.

Overall, the dataset consists primarily of longer acyl chains and aromatics, which together account for 68.8% (139/202) of the C_start_ domains. Taking a closer look at the differences in category proportions by phylogeny, we find differences in per-phylum category distribution. The most prevalent starter unit category differs among phyla: for *Pseudomonadota, Bacillota*, and *Actinomycetota*, the most prevalent categories are LCFA, MCFA, and AR, respectively. The two most prevalent genera, *Pseudomonas* and *Streptomyces*,account for 87 C_start_ domains (Figure S1A) from 85 of the 196 BGCs (43.4%). The dataset available for our study was relatively small, and there is limited data linking condensation starter domain sequences to chemical structures. Future annotation efforts, such as future iterations of MIBiG^26^ and ClusterCAD^33^, will be key to expanding the dataset and improving model performance. It is also helpful for these annotation efforts to identify all compounds produced by a BGC, so we can capture the promiscuity of condensation starter domains. Combining more data points along with promiscuity could enable more complex models that would ultimately improve our ability to predict the structures of unannotated BGCs.

Among the three classification tasks, we saw the best results for predicting whether the substrate is aromatic or aliphatic, likely due to the larger amount of available training data and the greater chemical difference between the two categories. The substrate specificity models predicting aliphatic starter size showed the weakest performance (Figure S5, Figure S7, Figure S9), likely because the SCFA and MCFA classes contained only 33 and 29 domain representatives, respectively. Another challenging aspect of the size prediction was the potential promiscuity of C_start_ domains in accommodating aliphatic structures of different sizes. For β-hydroxylation prediction, the distinction was generally clear, although other possible substitutions at the β-carbon may have complicated the prediction task. As described in Figure 1, there are multiple pathways for biosynthesis and incorporation of the acyl chains. It is likely that in many cases, the C_start_ domain is not the only determinant of specificity. To improve the accuracy of predictions, more information may be needed such as the fatty acid composition within the cells or the products of other polyketide BGCs, but when searching for the products of new BGCs, this information would not be readily available. Only using the C_start_ sequence does pose challenges and limits to the model performance, but it is the only strategy that covers all cases.

**Figure 3.**
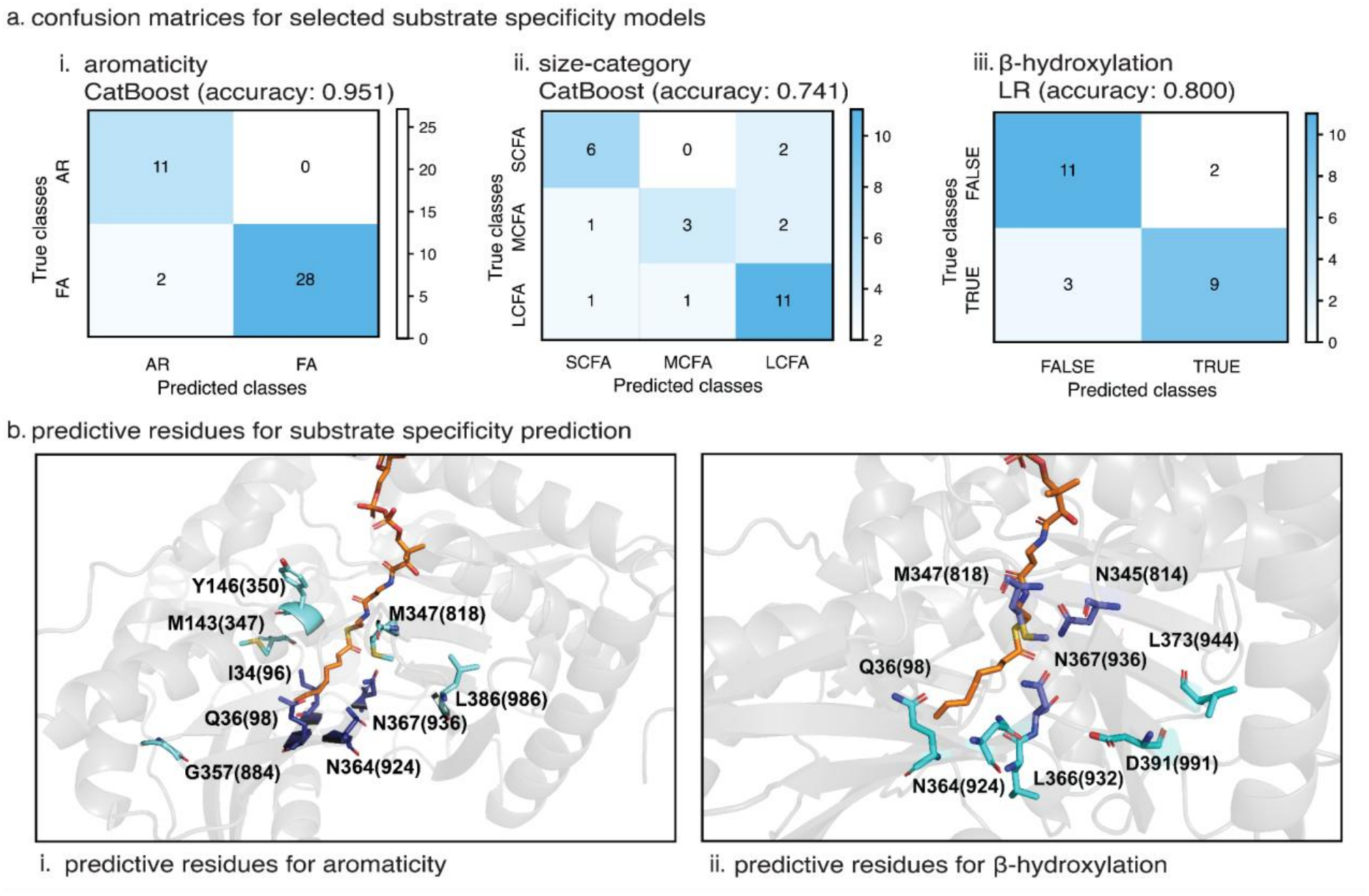
Model performance and feature importance. **a)** Confusion matrices of the selected models on the test sets for the prediction of aromaticity using CatBoost (i), size-category using CatBoost (ii), and β-hydroxylation using LR (iii). **b)** The most predictive residues for acyl-CoA substrate specificity prediction between (i) aromatic vs. non-aromatic substrates and (ii) β-hydroxylation vs. non-β-hydroxylation mapped onto the crystal structure of the C_start_ domain from RzmA (rcsb:7C1S^23^). Dark blue and cyan residues are the most important for prediction. The acyl substrate is colored orange. The residues are labeled with the position in the RzmA protein and the alignment position in parentheses. Residue importance was assessed using a full-data CatBoost model for aromaticity and a full-data LR model for β-hydroxylation.

## Conclusion

We developed machine learning classifiers for several important structural properties of NRPS C_start_ domain substrates. We also compared two different methods for phylogenetic placement of C_start_ domain substrates. The updated classifiers achieved held-out accuracies of 95.1%, 74.1%, and 80.0% for aromaticity, starter size, and β-hydroxylation, respectively. Using the machine learning classification models, we were able to identify the most predictive residues that likely contribute to substrate specificity in C_start_ domains. These residues can serve as targets for modification in *in vitro* experiments. The biggest limitation in understanding condensation starter domains and acyl initiation in greater depth is the size of the dataset. Expanding the number of annotated condensation starter domains and their substrates, with more experimentally verified data on substrate specificity, would help determine the true variance in specificity for a given C_start_ domain. However, the fact that the most important features in our models map to residues that are physically close to the substrate, even in low-data regimes, shows promise for the application of classical machine learning methods to improve our mechanistic understanding of C_start_ substrate recognition. Ultimately, integrating C_start_ domain substrate prediction into a widely adopted framework like antiSMASH^34^, could enable more complete reconstruction of NRPS product structures directly from biosynthetic gene clusters. We made our substrate specificity predictors available as part of a command line tool which can be installed locally from https://github.com/axt-k/cstarters.

## Experimental section

All code used for analysis was written in Python 3.11.

### Figure Visualization

Chemical structures were drawn using ChemDraw version 22.2.0. The three-dimensional cartoon drawing of RzmA in Figure 1 was drawn using USCF Chimera version 1.18. The binding pocket displayed in Figure 3 was visualized in PyMOL version 2.5.4.

### Dataset Creation and Featurization

The manually curated dataset comprises 382 compound-associated records from 196 MIBiG version 4^26^ BGCs, representing 202 C_start_ domains, with six BGCs contributing two C_start_ domains each. Individual BGCs may produce multiple SAN variants.

For ML, one representative entry per C_start_ was selected, using the category priority AR > LCFA > MCFA > SCFA > generic FA, based on the largest reported SAN by carbon count. A SAN is either classified as aromatic (AR) or as aliphatic: fatty acid (FA), short-chain fatty acid (SCFA), medium-chain fatty acid (MCFA), or long-chain fatty acid (LCFA). For acyl size classification a structure with ≤6 carbons was considered SCFA, 7-9 was MCFA, and ≥10 was LCFA. For aliphatic starters, we prioritized the largest available size class, because we hypothesized that the domain’s binding pocket would limit the acyl size while still allowing smaller structures. The alternative would be to use the most prevalent substrate, but this data was less available than a list of compounds. The 202 entries comprise 67 AR, 33 SCFA, 29 MCFA, 72 LCFA and one generic FA. The generic FA entry, ET-743, lacks a resolved SAN structure, and therefore contributes only to AR-versus-non-AR classification subsets. Before train/test splitting, the aromaticity dataset contains 67 AR and 135 non-AR entries, and the starter-size dataset contains 134 entries. The β-hydroxylation dataset contains 122 domains with a curated hydroxylation label, 57 positive and 65 negative, by counting the presence of a β-hydroxyl group on every acyl SAN. Acetate SANs were excluded from β-hydroxylation modelling because they lack a β-carbon.

In order to featurize the condensation starter domain sequences, they were first aligned to a reference crystal structure (rcsb:7C1S^23^) using MUSCLE version 5.1^35^. MUSCLE was used to build the reference alignment; query sequences supplied to the command line tool are added to this reference alignment with MAFFT^36^ using the “--add” option. The reference alignment is distributed with the source code and all quoted alignment positions refer to it. Residues from the aligned C_start_ domains were encoded using selected descriptors from a set of 15 numerical amino acid properties^37^. Examples of these properties are size, polarity, and secondary-structure propensities, such as alpha-helices and beta-sheets. Additionally, two average Van der Waals volumes of residues around the substrate-binding region were added as features for aliphatic starter size classification, excluding alignment gaps from these averages. Beginning with the full set of encoded residues from the alignment, features were removed through iterative evaluation of their effects on model performance. A full list of the final features for each classification can be found in the machine learning Jupyter Notebook files in the source code. For aromaticity prediction, six amino acid properties were used across nine alignment positions, with 17 selected position-property combinations retained as features. For aliphatic starter size prediction, five properties were encoded at each of 21 positions (21 × 5 = 105 features), supplemented by two average van der Waals-volume features, giving 107 features in total. For β-hydroxylation prediction, six properties were used across eight positions, with nine selected position-property combinations retained as features.

The cheminformatics analysis retained all available structurally defined SAN variants, allowing multiple entries per C_start_. Where complete parent-compound structures were unavailable, SAN structures or class labels could be deduced from publications linked in MIBiG. Of 65 records lacking parent-compound structures, 61 contained resolved SAN structures and remained eligible for cheminformatics analysis. Entries with class information but unresolved SAN structures could still support the relevant ML models. Excluding six records without resolved SAN structures yielded a cheminformatics dataset of 376 records covering 351 distinct compound names, 192 BGCs, and 198 C_start_ domains. The full dataset is available in the data folder of the source code archived at https://doi.org/10.5281/zenodo.25059333.

### Mapping structural diversity of extracted acyl tail structures

SAN aliphatic starter units (i.e., short-chain fatty acid (SCFA, ≤6 carbons), medium-chain fatty acid (MCFA, 7-9 carbons), and long-chain fatty acid (LCFA, ≥10 carbons) starter units) share similar underlying core structures: a carboxylic acid with an extended carbon backbone with various saturation levels and moieties attached. We mapped these structural differences by aligning the backbone structures and counting the resulting aligned features. To do so, we used RDKit (version 2023.9.4^38^) to pinpoint the α-carbon of the lipid acid tail by searching for the carbonyl group. Then, we deployed a depth-first search on the molecular graph to find the longest carbon-only path in the aliphatic structure, thereby retrieving the ordered atom indices of the aliphatic backbone. We used pattern matching to count the presence/absence of moieties at every fatty acid backbone carbon index. Additionally, we retrieved the bond order between every sequentially positioned pair of fatty acid backbone carbon indices (Figure 2a-c).

To compare starter unit structures, we performed principal component analysis (PCA) on the starter unit Morgan fingerprints (radius 2, number of bits 2048, obtained with RDKit version 2023.9.4^38^). The PCA was performed using scikit-learn (version 1.9.0).

### Machine Learning Classification Methods

We trained support vector machine (SVM), logistic regression, and random forest models using scikit-learn^39^ (version 1.9.0) and gradient boosting models using CatBoost^40^ (version 1.2.10) for predicting the substrate specificity of the C_start_ domains. The amino acid positions selected for featurization were hypothesized to be in proximity to the binding substrate. To evaluate performance on the training set, five-fold cross-validation was performed. Model hyperparameters were tuned manually starting from scikit-learn and CatBoost defaults and the cross validation performance on the training set was evaluated (Tables S1-3). For model features, the model was trained, and less important features were culled; this process was repeated until a model was obtained that maximized prediction accuracy with the fewest features. Because the dataset was small, our goal was to only include the most important properties as features as an abundance of low signal features could result in overfitting. Once the model performance plateaued, it was trained on the full training dataset, and its final performance was evaluated on the 20% held-out test set. For aromaticity and size, the train/test split was stratified by the joint target-class/genus label using random seed 0, with strata containing fewer than two entries pooled into a RARE group. For β-hydroxylation, splitting was stratified by target class only, using random seed 2. We note that stratifying the train/test split by genus ensures similar taxonomic composition across sets but does not test extrapolation to unseen genera. Because related sequences appear in both train and test sets, the reported accuracies are likely overestimating generalization and should not be read as performance on unseen genera. The sizes of the held-out test sets for aromaticity, size, and beta-hydroxylation were 41, 27, and 25 pairs, respectively. Final predictors were selected by held-out accuracy, with ties resolved by balanced accuracy and then macro-F1; these evaluation sets therefore also informed model selection. For exploratory interpretation, feature importances were extracted from CatBoost models fitted to the full aromaticity and β-hydroxylation datasets. For position importances, the importances from different features that represented the same position were summed. Finally, with the full dataset (combining the training and test set), five-fold cross-validation was performed with randomized partitioning 100 times. The mean and standard deviation of the 100 mean five-fold accuracies were computed. The selected CatBoost aromaticity and size models and LR β-hydroxylation model were refitted on all 202, 134, and 122 eligible entries, respectively.

### Phylogenetic Predictions

All C_start_ domain sequences were aligned using MUSCLE version 5.1^35^. Four condensation domains (i.e., 2 _L_C_L_, 1 _D_C_L_, C_Dual_) were added to the alignment as outgroups. These outgroups were from BGC0000448 (Streptomyces, _L_C_L_), BGC0000413 (Pseudomonas, _L_C_L_), BGC0000379 (Streptomyces _D_C_L_), and BGC0001312 (Pseudomonas C_Dual_). A phylogenetic tree was constructed using iqtree2^41^ and FastTree using default parameters. The iqtree2 was labeled with starter categories with Tree Visualization By One Table (tvBOT)^42^ and shown in Figure S2. A map was created linking each condensation starter domain to its closest phylogenetic relative. For starter size prediction, we calculated accuracy only when both the query domain and its nearest neighbor had a defined aliphatic size class (SCFA, MCFA, or LCFA). We compared the accuracy of predicting the domain using the closest relative with machine learning methods.

## Supporting information

Supplemental file containing supplemental figures and tables

## Data Availability

Data for the biosynthetic gene clusters were downloaded from the MIBiG repository (https://mibig.secondarymetabolites.org/download; version 4). Source code and data for the cheminformatics analysis, and training and evaluating the models are available on GitHub (https://github.com/axt-k/cstarters), including a command line interface for inferring C_start_ domain substrate specificity, installable via pip from source (version 2.0.1). A snapshot of version 2.0.1 of the source code used for this manuscript has also been uploaded to Zenodo (https://doi.org/10.5281/zenodo.25059333) with DOI 10.5281/zenodo.25059333.

## Author Contributions

KA and DM performed research, interpreted data, made figures, and wrote the initial draft of the manuscript. JBV assisted KA in data analysis and making figures. MM aided KA’s technical training in ML model development and evaluation techniques for the project, and aided specifically in early ML model conceptualization and formulation of the aromaticity prediction model. MHM, JJJvdH, BT, and BP conceptualized the research project, provided feedback on research, and interpreted data. All authors reviewed and edited the manuscript.

