## Supplemental file containing supplemental figures and tables for "Predictive modeling of starter unit incorporation in bacterial nonribosomal peptides based on condensation starter domains"

### Supplemental Information


Kyle Axt[1‡], David Meijer[2‡], Jaclyn B. Vu[1], Molly Megraw[3], Marnix H. Medema[2], Justin J. J. van der Hooft[2,4*], Barbara Terlouw[2*], Benjamin Philmus[1*]

1. Department of Pharmaceutical Sciences, Oregon State University, Corvallis, Oregon, United States of America
2. Bioinformatics Group, Wageningen University & Research, Wageningen, the Netherlands
3. Department of Botany and Plant Pathology, Oregon State University, Corvallis, Oregon, United States of America
4. Department of Biochemistry, University of Johannesburg, Johannesburg, South Africa

[‡] First authors.
[*] Corresponding authors.
E-mail: benjamin.philmus@oregonstate.edu, justin.vanderhooft@wur.nl, barbara.terlouw@wur.nl


#### Table of contents


Figure S1. Phylogenetic distribution of the machine learning dataset. ... 2

Figure S2. Phylogenetic tree of condensation starter domains with outgroups added. ... 3

Figure S3. Sequence logo plots generated for the most important alignment positions for classification of aromaticity (AB) and beta-hydroxylation (CD). ... 4

Figure S4. Confusion matrices for aromaticity prediction training set evaluations. ... 5

Figure S5. Confusion matrices for aromaticity prediction test set evaluations. ... 6

Figure S6. Confusion matrices for aliphatic size prediction training set evaluations. ... 7

Figure S7. Confusion matrices for aliphatic size prediction test set evaluations. ... 8

Figure S8. Confusion matrices for β-hydroxylation prediction training set evaluations. ... 9

Figure S9. Confusion matrices for β-hydroxylation prediction test set evaluations. ... 10

Table S1. Non-default settings used to train aromaticity models for evaluation. ... 11

Table S2. Non-default settings used to train β-hydroxylation models for evaluation. ... 12

Table S3. Non-default settings used to train size-category models for evaluation. ... 13

Table S4. Five-fold cross-validation accuracy (%) within the training subset for aromaticity classification (n = 161). ... 14

Table S5. Five-fold cross-validation accuracy (%) within the training subset for aliphatic size classification (n = 107). ... 14

Table S6. Five-fold cross-validation accuracy (%) within the training subset for β-hydroxylation classification (n = 97). ... 15

Table S7. Test set performance metrics for aromaticity prediction (n = 41). Sensitivity and specificity treat AR as the positive class. ... 15

Table S8. Test set performance metrics for aliphatic size prediction (n = 27). ... 16

Table S9. Test set performance metrics for β-hydroxylation prediction (n = 25). Sensitivity and specificity treat TRUE as the positive class. ... 16

A)

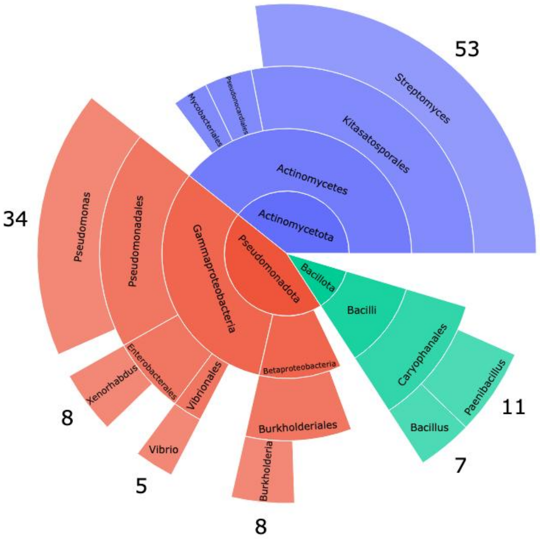


B)

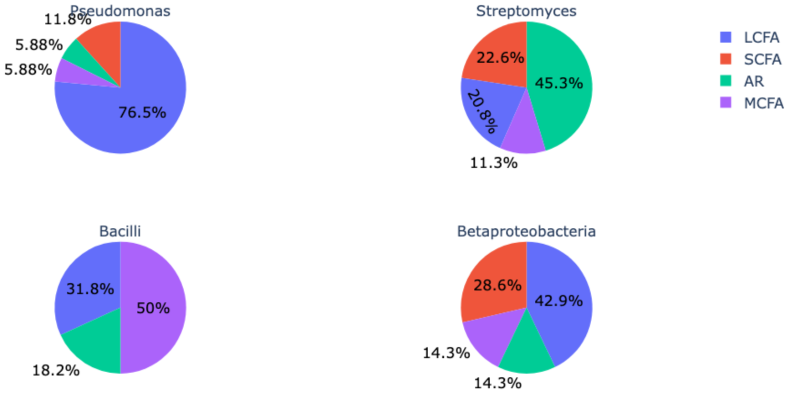


**Figure S1. Taxonomic distribution of the machine learning dataset.**
A) The sunburst shows the 196 of 202 $C_{start}$ domains with complete taxonomic annotations. Only taxa represented by at least five domains are labeled. Numbers on the outer ring indicate the number of domains in each labeled genus. B) Starter unit category proportions for the genera *Pseudomonas* and *Streptomyces* and the classes *Bacilli* and *Betaproteobacteria*. AR=Aromatic, SCFA=Short Chain Fatty Acid, MCFA=Medium Chain Fatty Acid, LCFA=Long Chain Fatty Acid, FA=Fatty Acid of Unknown Length.

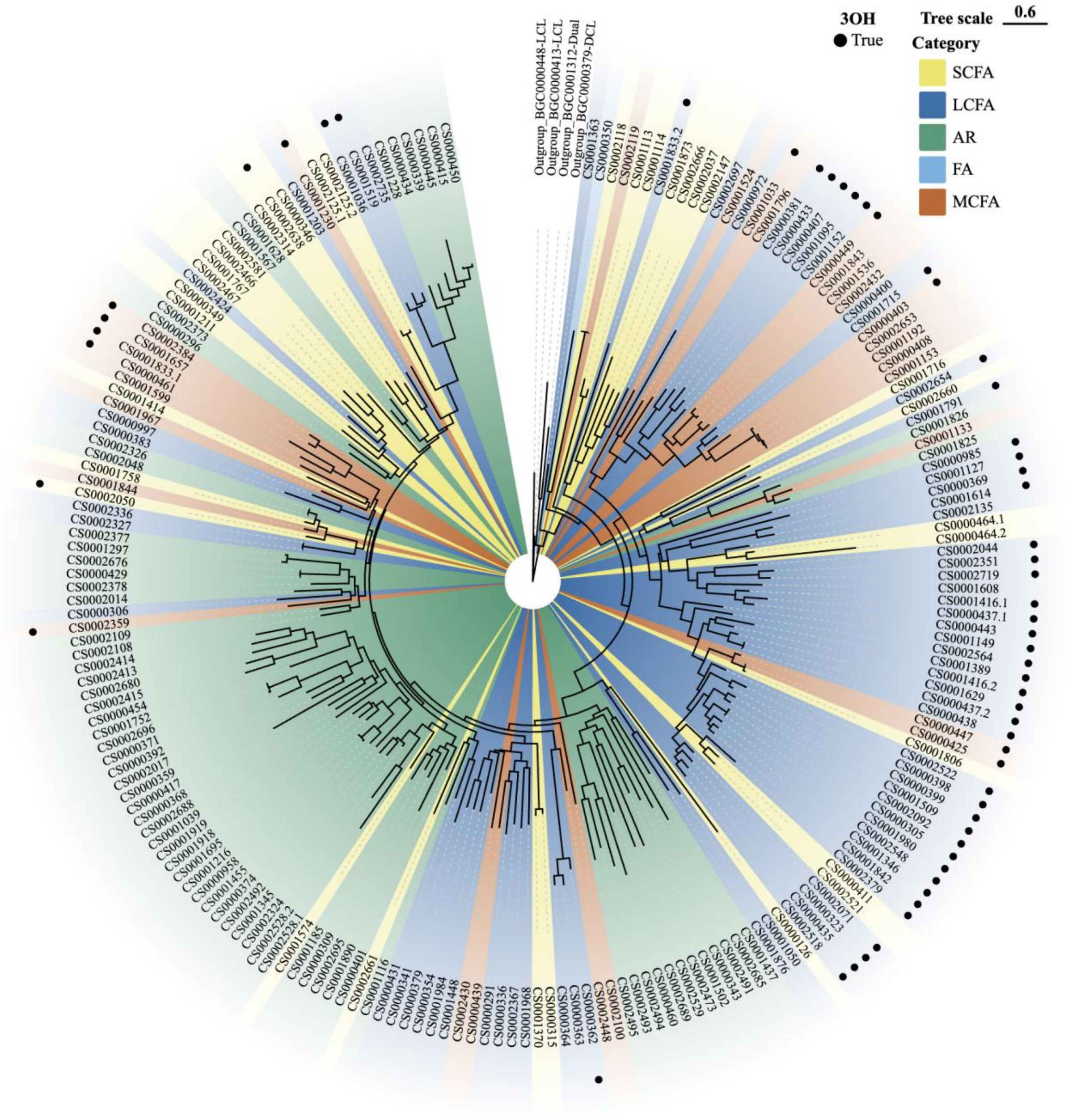


**Figure S2. Phylogenetic tree of condensation starter domains with outgroups added.** Outgroups chosen were other types of condensation domains (HET=Heterocyclization, LCL= $^{L}C_{L}$, DCL=$^{D}C_{L}$).

**A)**

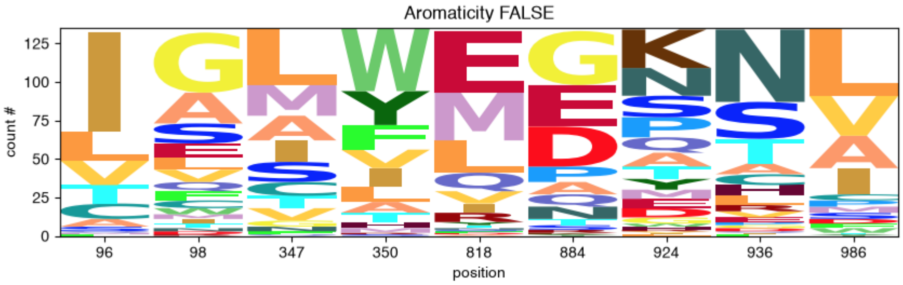



**B)**

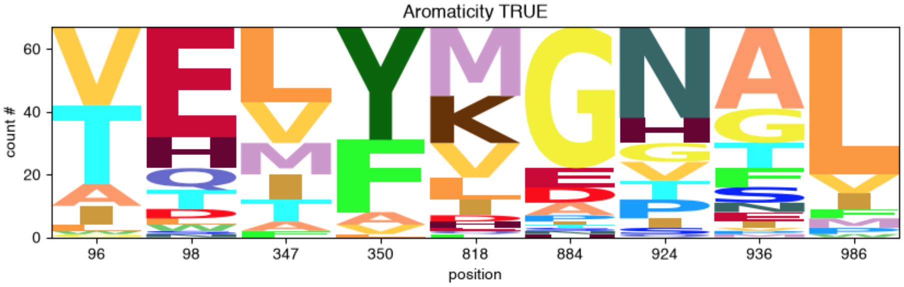



**C)**

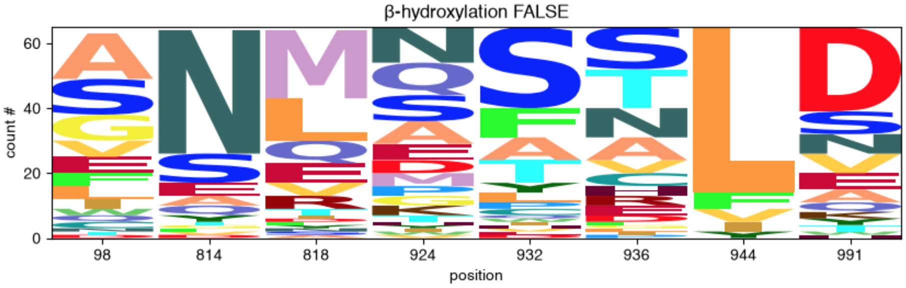



**D)**

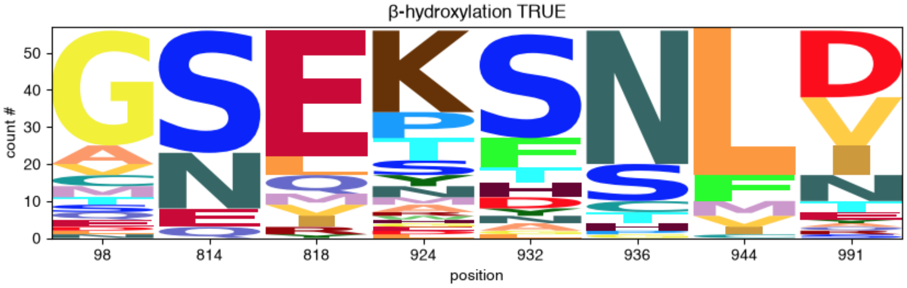



**Figure S3. Sequence logo plots generated for the most important alignment positions for classification of aromaticity (AB) and beta-hydroxylation (CD).**

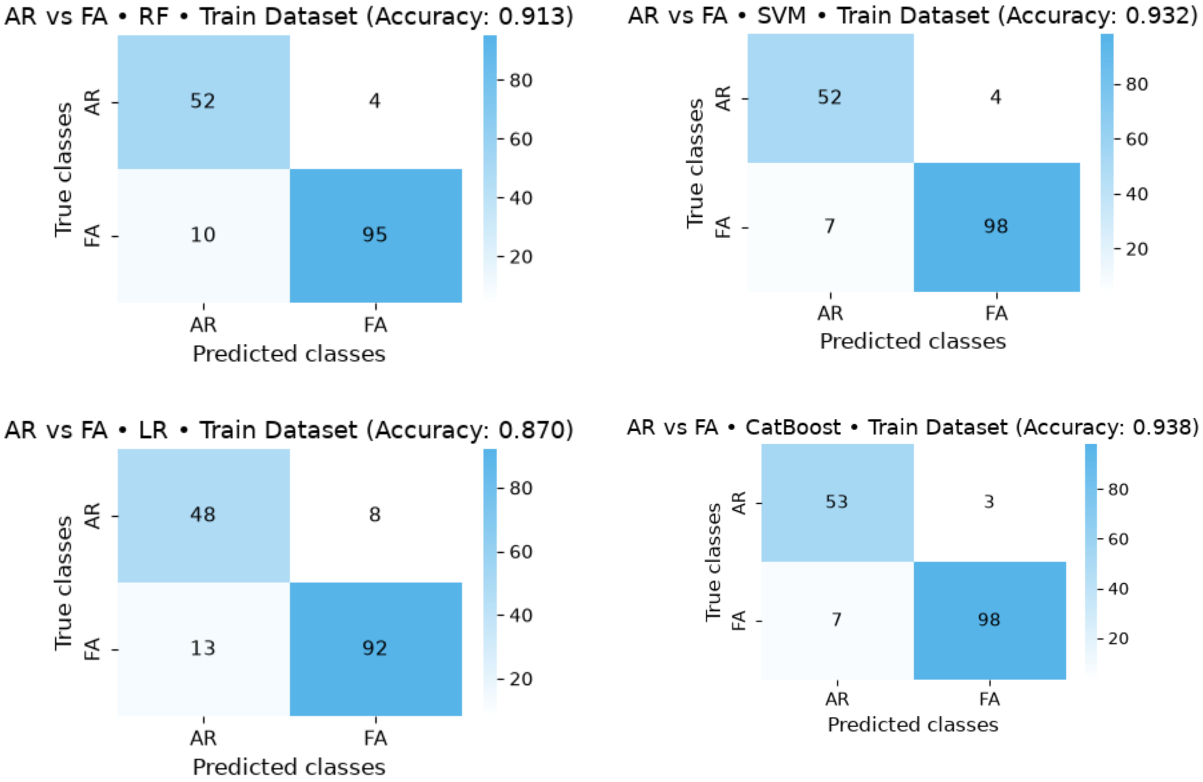



**Figure S4. Confusion matrices for aromaticity prediction training set evaluations.**

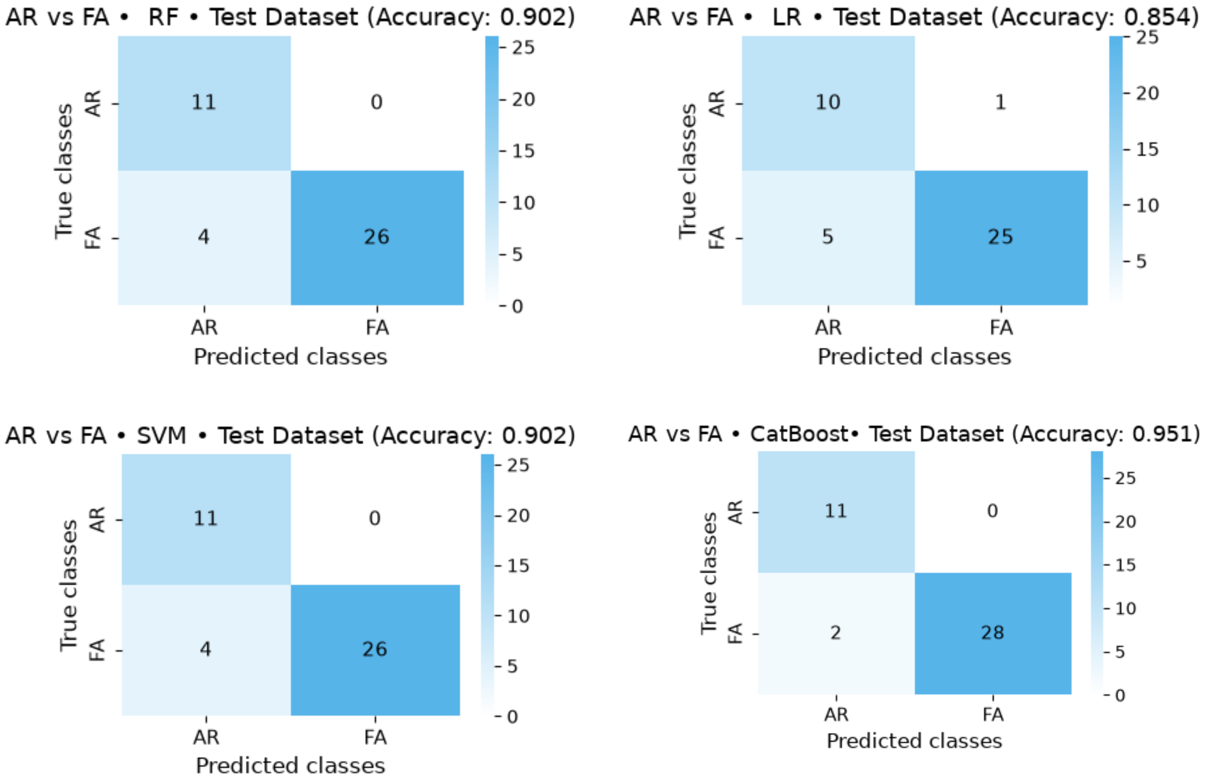


**Figure S5. Confusion matrices for aromaticity prediction test set evaluations.**
FA=non-aromatic fatty acid; AR=aromatic starter group; RF=Random Forest; LR=Logistic regression; SVM=Support Vector Machines.

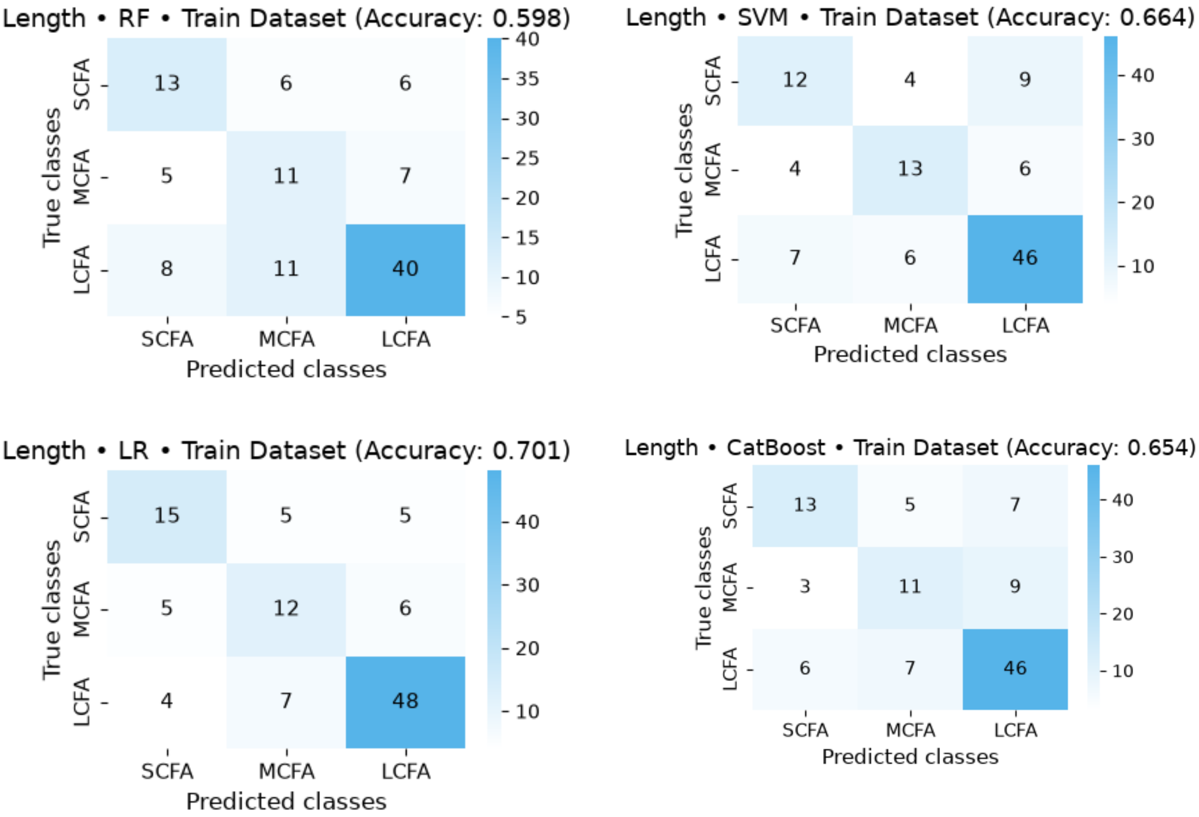


**Figure S6. Confusion matrices for aliphatic size prediction training set evaluations.** SCFA=Short Chain Fatty Acid ($\leq 6$ carbons); MCFA=Medium Chain Fatty Acid (7-9 carbons); LCFA-Long Chain Fatty Acid ($\geq 10$ carbons); RF=Random Forest; LR=Logistic regression; SVM=Support Vector Machines.

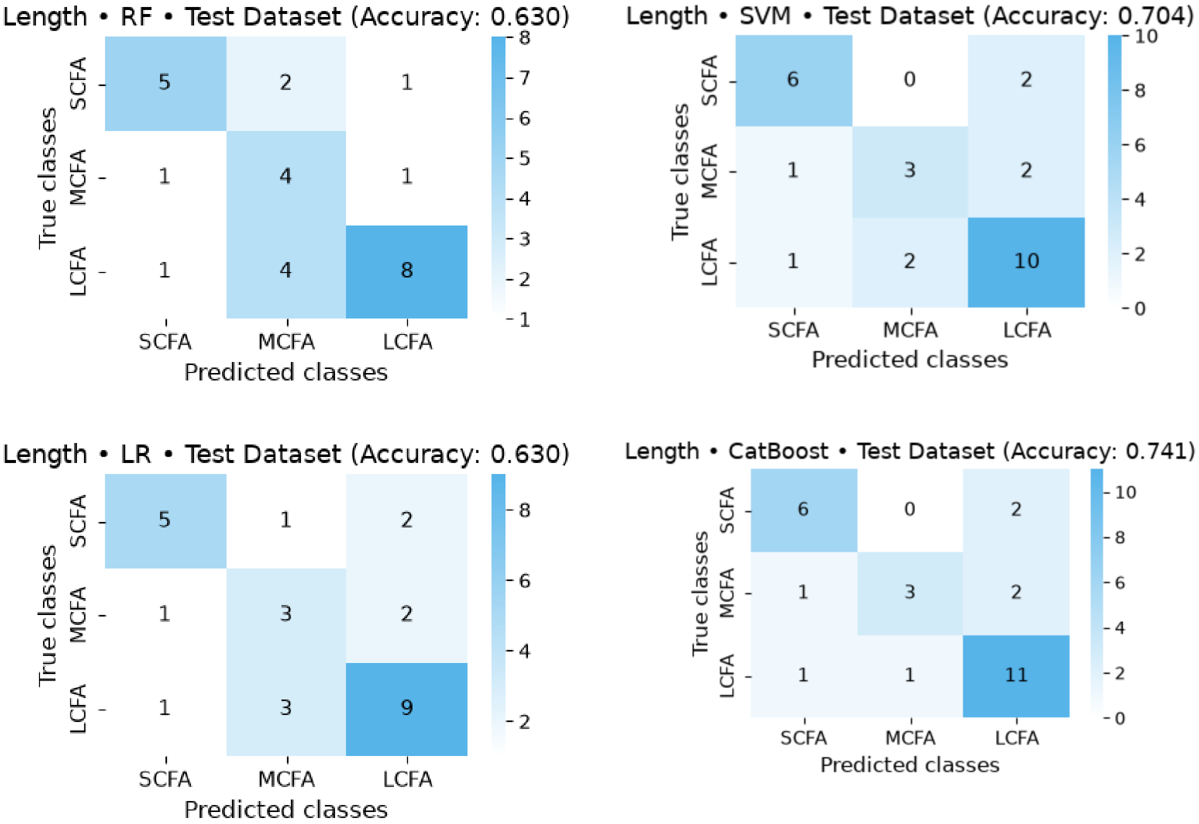


**Figure S7. Confusion matrices for aliphatic size prediction test set evaluations.**
SCFA=Short Chain Fatty Acid ($\leq 6$ carbons); MCFA=Medium Chain Fatty Acid (7-9 carbons); LCFA-Long Chain Fatty Acid ($\geq 10$ carbons); RF=Random Forest; LR=Logistic regression; SVM=Support Vector Machines.

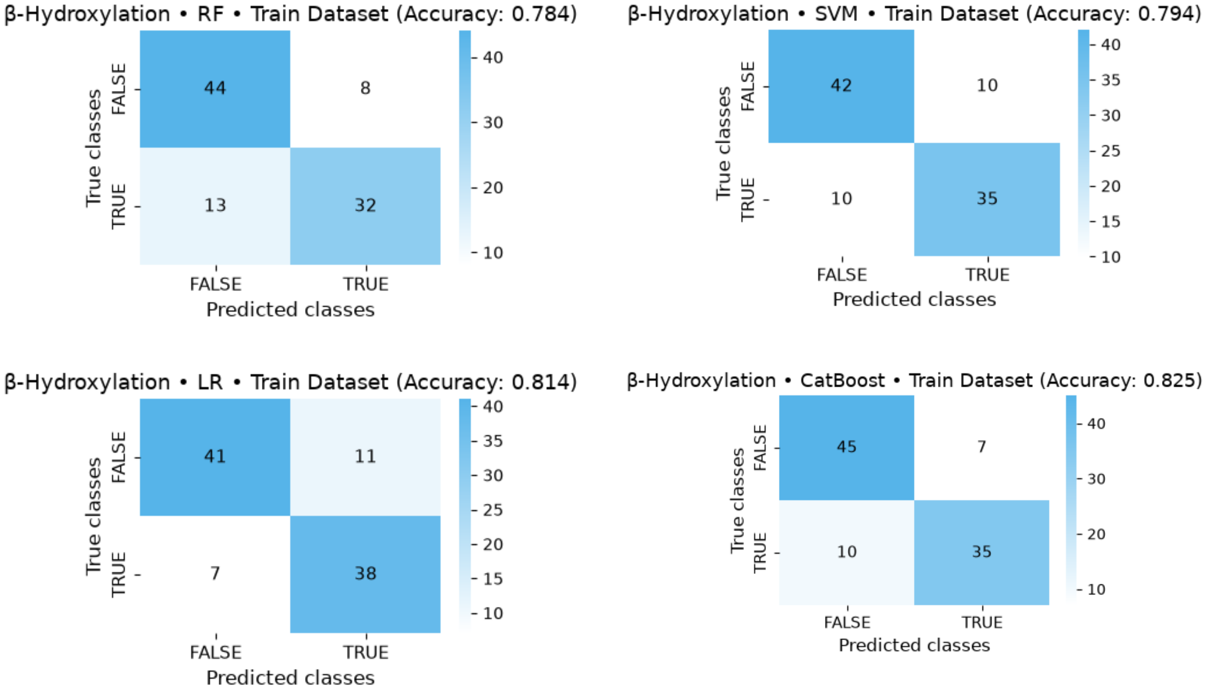


**Figure S8. Confusion matrices for β-hydroxylation prediction training set evaluations.** RF=Random Forest; LR=Logistic regression; SVM=Support Vector Machines.

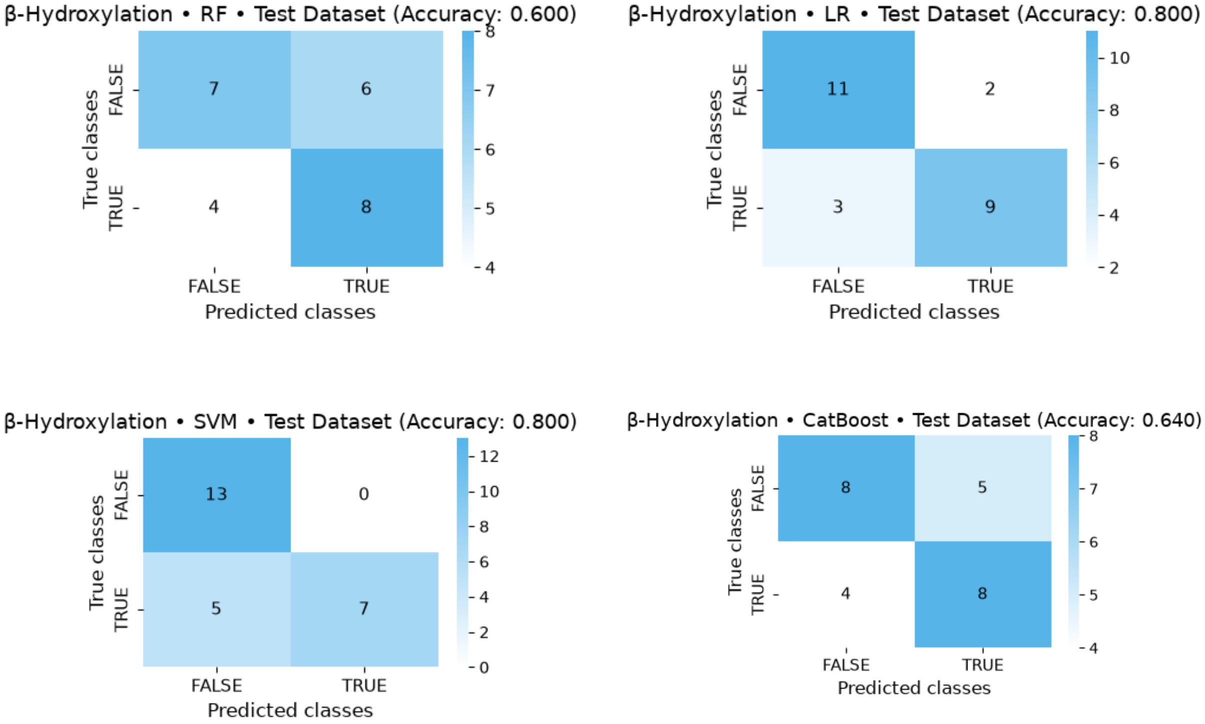


**Figure S9. Confusion matrices for β-hydroxylation prediction test set evaluations.**
RF=Random Forest; LR=Logistic regression; SVM=Support Vector Machines.

**Table S1. Non-default settings used to train aromaticity models for evaluation.**

| Model | Non-default settings |
| --- | --- |
| Random forest (scikit-learn) | class_weight=”balanced”<br>ccp_alpha=0.01<br>max_depth=9<br>min_samples_leaf=3<br>max_leaf_nodes=7<br>min_samples_split=8<br>max_features=”log2”<br>n_estimators=100<br>random_state=0 |
| Support vector machine (scikit-learn) | probability=True<br>C=1.9<br>class_weight=”balanced”<br>random_state=0 |
| Logistic regression (scikit-learn) | solver=”liblinear”<br>class_weight=”balanced”<br>C=0.3 |
| Gradient boosting (CatBoost) | iterations=250<br>learning_rate=0.03<br>depth=3<br>l2_leaf_reg=3<br>loss_function=”Logloss”<br>auto_class_weights=”balanced”<br>random_seed=0<br>verbose=0 |

**Table S2. Non-default settings used to train β-hydroxylation models for evaluation.**

| Model | Non-default settings |
| --- | --- |
| Random forest (scikit-learn) | class_weight=”balanced”<br>ccp_alpha=0.02<br>max_depth=2<br>min_samples_leaf=2<br>max_leaf_nodes=3<br>min_samples_split=2<br>max_features=”log2”<br>n_estimators=100<br>random-state=2 |
| Support vector machine (scikit-learn) | probability=True<br>C=2.25<br>class_weight=”balanced”<br>kernel=”rbf”<br>random_state=2 |
| Logistic regression (scikit-learn) | solver=”liblinear”<br>class_weight=”balanced”<br>C=1.04 |
| Gradient boosting (CatBoost) | iterations=250<br>learning_rate=0.10<br>depth=3<br>l2_leaf_reg=8<br>loss_function=”Logloss”<br>auto_class_weights=”balanced”<br>random_seed=2<br>verbose=0 |

**Table S3. Non-default settings used to train size-category models for evaluation.**

| Model | Non-default settings |
| --- | --- |
| Random forest (scikit-learn) | class_weight=”balanced”<br>ccp_alpha=0.01<br>max_depth=15<br>min_samples_leaf=1<br>max_leaf_nodes=4<br>min_samples_split=8<br>n_estimators=100<br>max_features=”log2”<br>random_state=0 |
| Support vector machine (scikit-learn) | probability=True<br>C=0.1<br>kernel=”linear”<br>degree=3<br>class_weight=”balanced”<br>random_state=0 |
| Logistic regression (scikit-learn) | solver=”newton-cg”<br>class_weight=”balanced”<br>C=0.01 |
| Gradient boosting (CatBoost) | iterations=175<br>learning_rate=0.2<br>depth=4<br>l2_leaf_reg=3<br>loss_function=”MultiClass”<br>auto_class_weights=”balanced”<br>random_seed=0<br>verbose=0 |

**Table S4. Five-fold cross-validation accuracy (%) within the training subset for aromaticity classification (n = 161).**

| Model | Cross Validation Folds | | | | | Average |
| --- | --- | --- | --- | --- | --- | --- |
| Random forest (scikit-learn) | 81.8 | 90.6 | 100.0 | 87.5 | 96.9 | 91.4 |
| Support vector machine (scikit-learn) | 87.9 | 90.6 | 100.0 | 90.6 | 96.9 | 93.2 |
| Logistic regression (scikit-learn) | 87.9 | 81.2 | 93.8 | 84.4 | 87.5 | 87.0 |
| Gradient boosting (CatBoost) | 87.9 | 90.6 | 100.0 | 93.8 | 96.9 | 93.8 |

**Table S5. Five-fold cross-validation accuracy (%) within the training subset for aliphatic size classification (n = 107).**

| Model | Cross Validation Folds | | | | | Average |
| --- | --- | --- | --- | --- | --- | --- |
| Random forest (scikit-learn) | 59.1 | 50.0 | 66.7 | 61.9 | 61.9 | 59.9 |
| Support vector machine (scikit-learn) | 54.5 | 68.2 | 71.4 | 66.7 | 71.4 | 66.5 |
| Logistic regression (scikit-learn) | 59.1 | 72.7 | 71.4 | 76.2 | 71.4 | 70.2 |
| Gradient boosting (CatBoost) | 54.5 | 63.6 | 66.7 | 66.7 | 76.2 | 65.5 |

**Table S6. Five-fold cross-validation accuracy (%) within the training subset for β-hydroxylation classification (n = 97).**

| Model | Cross Validation Folds | | | | | Average |
| --- | --- | --- | --- | --- | --- | --- |
| Random forest (scikit-learn) | 60.0 | 80.0 | 84.2 | 84.2 | 84.2 | 78.5 |
| Support vector machine (scikit-learn) | 65.0 | 90.0 | 73.7 | 73.7 | 94.7 | 79.4 |
| Logistic regression (scikit-learn) | 70.0 | 85.0 | 78.9 | 78.9 | 94.7 | 81.5 |
| Gradient boosting (CatBoost) | 65.0 | 75.0 | 84.2 | 89.5 | 100.0 | 82.7 |

**Table S7. Test set performance metrics for aromaticity prediction (n = 41). Sensitivity and specificity treat AR as the positive class.**

| Model | Balanced Accuracy | Macro Averaged F1 | Sensitivity | Specificity | Adjusted Mutual Information | Accuracy (%) |
| --- | --- | --- | --- | --- | --- | --- |
| Random forest (scikit-learn) | 0.933 | 0.887 | 1.000 | 0.867 | 0.588 | 90.2 |
| Support vector machine (scikit-learn) | 0.933 | 0.887 | 1.000 | 0.867 | 0.588 | 90.2 |
| Logistic regression (scikit-learn) | 0.871 | 0.831 | 0.909 | 0.833 | 0.383 | 85.4 |
| Gradient boosting (CatBoost) | 0.967 | 0.941 | 1.000 | 0.933 | 0.733 | 95.1 |

**Table S8. Test set performance metrics for aliphatic size prediction (n = 27).**

| Model | Balanced Accuracy | Macro Averaged F1 | SCFA Recall | MCFA Recall | LCFA Recall | Adjusted Mutual Information | Accuracy (%) |
|---|---|---|---|---|---|---|---|
| Random forest (scikit-learn) | 0.636 | 0.621 | 0.625 | 0.667 | 0.615 | 0.128 | 63.0 |
| Support vector machine (scikit-learn) | 0.673 | 0.679 | 0.750 | 0.500 | 0.769 | 0.215 | 70.4 |
| Logistic regression (scikit-learn) | 0.606 | 0.607 | 0.625 | 0.500 | 0.692 | 0.095 | 63.0 |
| Gradient boosting (CatBoost) | 0.699 | 0.712 | 0.750 | 0.500 | 0.846 | 0.251 | 74.1 |

**Table S9. Test set performance metrics for β-hydroxylation prediction (n = 25). Sensitivity and specificity treat TRUE as the positive class.**

| Model | Balanced Accuracy | Macro Averaged F1 | Sensitivity | Specificity | Adjusted Mutual Information | Accuracy (%) |
|---|---|---|---|---|---|---|
| Random forest (scikit-learn) | 0.603 | 0.599 | 0.667 | 0.538 | 0.000 | 60.0 |
| Support vector machine (scikit-learn) | 0.792 | 0.788 | 0.583 | 1.000 | 0.395 | 80.0 |
| Logistic regression (scikit-learn) | 0.798 | 0.799 | 0.750 | 0.846 | 0.257 | 80.0 |
| Gradient boosting (CatBoost) | 0.641 | 0.640 | 0.667 | 0.615 | 0.028 | 64.0 |
